# GLP scaled-up 3D hydrogel technology provides transplant-ready high-quality islet mass with extended shelf-life while proactively adjusting the islet transcriptome

**DOI:** 10.64898/2026.12.22.775906

**Authors:** Meirigeng Qi, Keiko Omori, Chris Orr, Luis Valiente, Joshua Verret, Amber Tucker, Shiela Bilbao, Jeffrey Rawson, Nelson Gonzalez, Juan Cuadra, Janine C. Quijano, Kevin Jou, Tyler Kevin Miller, Katherine T. Arana, Jeffrey S. Isenberg, Fouad Kandeel

**Author notes:** **Correspondence:** Meirigeng Qi, M.D., Ph.D., Department of Translational Research & Cellular Therapeutics Arthur Riggs Diabetes & Metabolism Research Institute, City of Hope National Medical Center 1500 Duarte Road, Duarte, CA, Keiko Omori, M.D., Ph.D., Department of Translational Research & Cellular Therapeutics Arthur Riggs Diabetes & Metabolism Research Institute, City of Hope National Medical Center 1500 Duarte Road, Duarte, CA.

## Abstract

Clinical islet transplantation (IT) is an FDA-approved means of restoring insulin production in individuals with extreme type 1 diabetes and hypoglycemia unawareness. However, isolated human islets rapidly deteriorate necessitating near immediate transplantation. This hinders widespread access to IT. To extend and improve the shelf-life of isolated human islets for clinical IT, we developed a scalable technology that provides high-quality transplant-sufficient islet mass (>300,000 IEQ) with increased shelf-life. Human islets were cultured in current good manufacturing practice (cGMP)-compliant, large-volume chambers and 3D hydrogel matrix for 2 weeks. Scaled-up long-term cultured islets met City of Hope National Medical Center clinical release criteria for purity, viability, glucose-stimulated insulin secretion, and oxygen consumption. When transplanted into diabetic mice, scaled-up long-term 3D hydrogel cultured islets reversed diabetes in recipient animals and were not inferior to benchmark 72-hour 2D cultured islets (non-inferiority margin of 21.9%). RNA sequencing revealed that 3D hydrogel culture reshaped the human islet transcriptome, driving marked downregulation of pro-apoptotic and pro-inflammatory networks and genes (TNF-alpha signaling via NF-kappaB, epithelial-mesenchymal transition, *THBS1*), while preserving core beta cell identity gene RNAs (*INS*, *MAFA*, *MAFB*, *PDX1*, *SLC2A2*, *IAPP*). These findings demonstrate the positive impact of the 3D hydrogel-based biotechnology and its practical clinically appropriate feasibility.

## 1 Introduction

Allogeneic human islet cell therapy was approved by the U.S. Food and Drug Administration in individuals with severe type 1 diabetes (T1D) (Piemonti et al., 2021). Beyond restoring endogenous insulin, clinical islet transplantation (IT) relieves life-threatening hypoglycemia unawareness, and may confer a survival advantage for individuals with T1D (Isenberg and Kandeel, 2025). But human islets cannot be preserved for any length of time and must be administered no later than 3 days after isolation. This limitation has remained an ongoing and substantial barrier to IT access (Chhabra and Brayman, 2014; Kandeel et al., 2021).

Maintaining isolated human islets in medium and 2D culture plates for ≤72 hours prior to IT is the standard approach (Qi et al., 2026). In this situation, the islets float and settle repetitively on the surface of the culture plate and experience intermittent shaking. The culture plate-media combination deprives islets of the natural biomechanical cues derived from the extracellular matrix (ECM) that support islets *in situ*. To make up for the lack of biomechanical cues, a semi-solid hydrogel was employed to impart biomechanical support to islets for up to 4 weeks (Omori et al., 2024), but it was unknown if this approach could be adapted further.

In this study, we report GLP scaled-up long-term 3D hydrogel cultured human islets using cGMP-compliant, gas-permeable, rapid-expansion culture chambers (G-Rex 100). Optimized hydrogel formulation, gelation mechanics, and non-enzymatic recovery protocols enabled efficient, high-yield retrieval of islets after 2 weeks of culture. Furthermore, the scale-up technology provided a clinical islet dose (≥ 300,000 IEQ) that met or exceeded City of Hope National Medical Center release criteria for viability, purity, metabolic activity, insulin content, and glucose-stimulated insulin secretion. The scaled-up long-term 3D hydrogel cultured islets were on par with fresh islets at normalizing glucose in diabetic rodents, and the scaled-up islets experienced a proactive shift in their transcriptome.

## 2 Materials and methods

### Study design

Study details are shown in **Figure 1**. Scale-up of islet mass was undertaken with the intent of obtaining adequate cell product capable of satisfying clinical islet transplantation. The details of how islets were embedded in the 3D hydrogel were reported (Omori et al., 2024).

**Figure 1.**
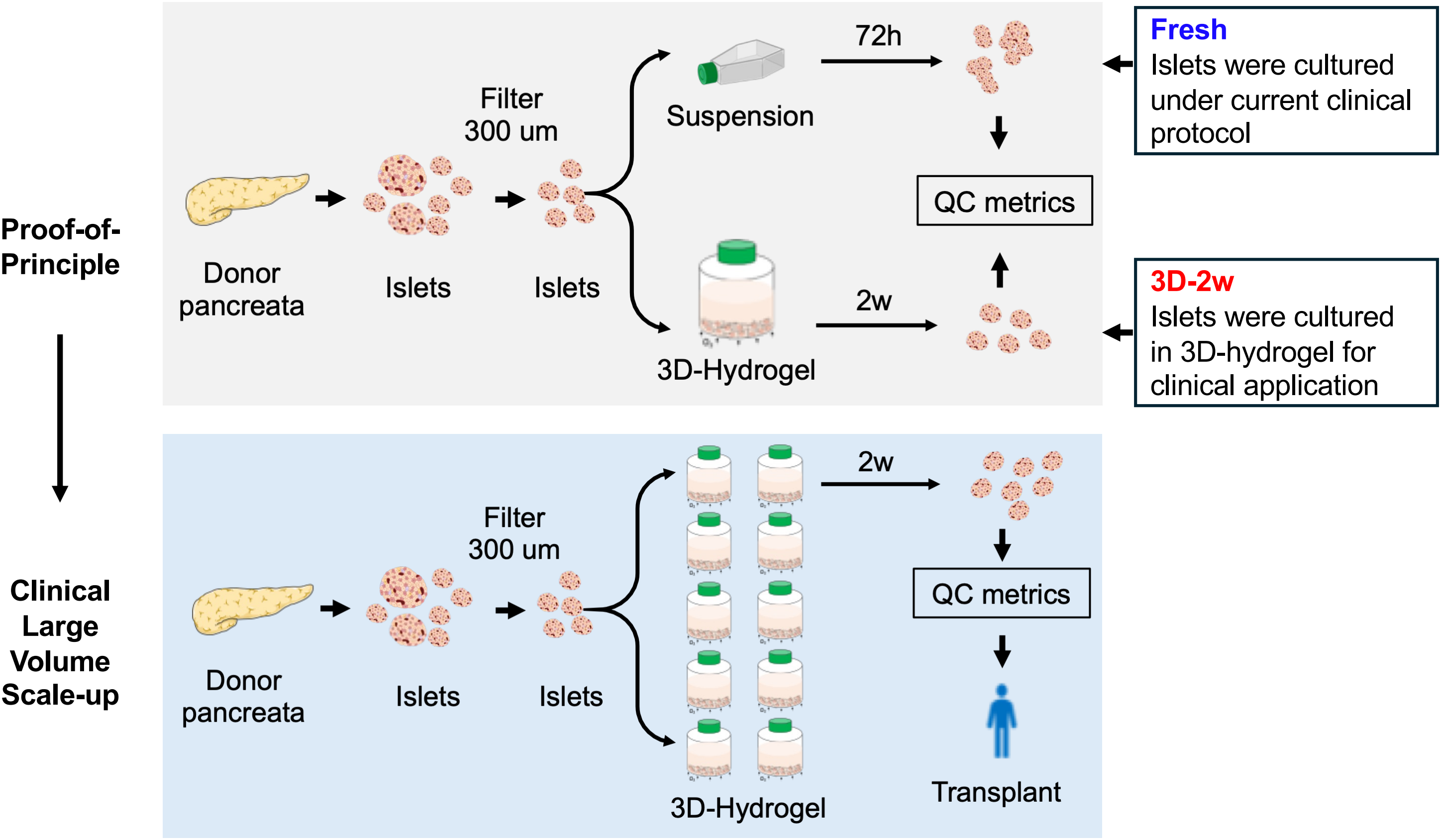
GLP scaled-up long-term 3D hydrogel cultured islet study design. An illustration of the GLP large volume scale-up study. Human islets (∼300,000 IEQ) were cultured in 8-10 G-Rex 100 chambers under cGMP standards. After 2 weeks, the islets were harvested from the 3D hydrogel, and QC tests were performed.

### Organs

Consent for organ usage was obtained by the procurement organization. Donor information was deidentified. Processing and islet isolation was carried out at City of Hope National Medical Center under approval from the Institutional Review Board (IRB protocol #23648). Organ acceptance was based on criteria we published (Omori et al., 2024; Qi et al., 2026). Donor biometrics, organ handling information, and islet isolation details are noted in **Table 1**.

**Table 1.** Donor demographics, and organ and islet metrics.

|  | **Age** | **Sex** | **BMI (kg/m<sup>2</sup>)** | **HbA1c (%)** | **COD** | **WIT (hrs)** | **CIT (hrs)** | **Purity (%)** | **Viability (%)** | **TCT (hrs)** |
|---|---|---|---|---|---|---|---|---|---|---|
| 1 | 36 | F | 30.3 | 4.8 | CVA | 0.33 | 12.5 | 95 | 91 | 28.5 |
| 2 | 20 | M | 43 | 5.8 | A | 0 | 7 | 90 | 98 | 55 |
| 3 | 49 | F | 24.6 | 5.5 | HT | 0 | 9.7 | 84 | 99 | 91.5 |
| 4 | 48 | M | 25.8 | 5.6 | CVA | 0.43 | 8.9 | 96 | 95 | 45 |
| 5 | 38 | F | 29.7 | 4.3 | CVA | 0 | 8.7 | 85 | 95 | 22.5 |

BMI, body mass index; HbA1c, hemoglobin A1c; COD, cause of death; CVA, cardiovascular accident; A, anoxia; HT, head trauma; WIT, warm ischemia time, hours; CIT, cold ischemia time, hours; TCT, total culture time, hours.

### Islet metrics

Islet viability, yield, and perifusion assays were performed and quantified as published (Qi et al., 2021; Omori et al., 2024; Qi et al., 2026). Islet glucose-stimulated oxygen consumption rate (OCR) was measured with a Seahorse XFe24 analyzer (Agilent, Santa Clara, CA, USA). OCR fold change was derived as the fold difference between the baseline OCR of islets in 3 mM glucose (49 minutes incubation) and followed by stimulated OCR in 20 mM glucose for the same period (Qi et al., 2026). Insulin and DNA content in the islets were measured as noted (Qi et al., 2018). Information on reagents, products, manufacturers, validation of the same, and other quality controls is found in **Table 2**.

**Table 2.**
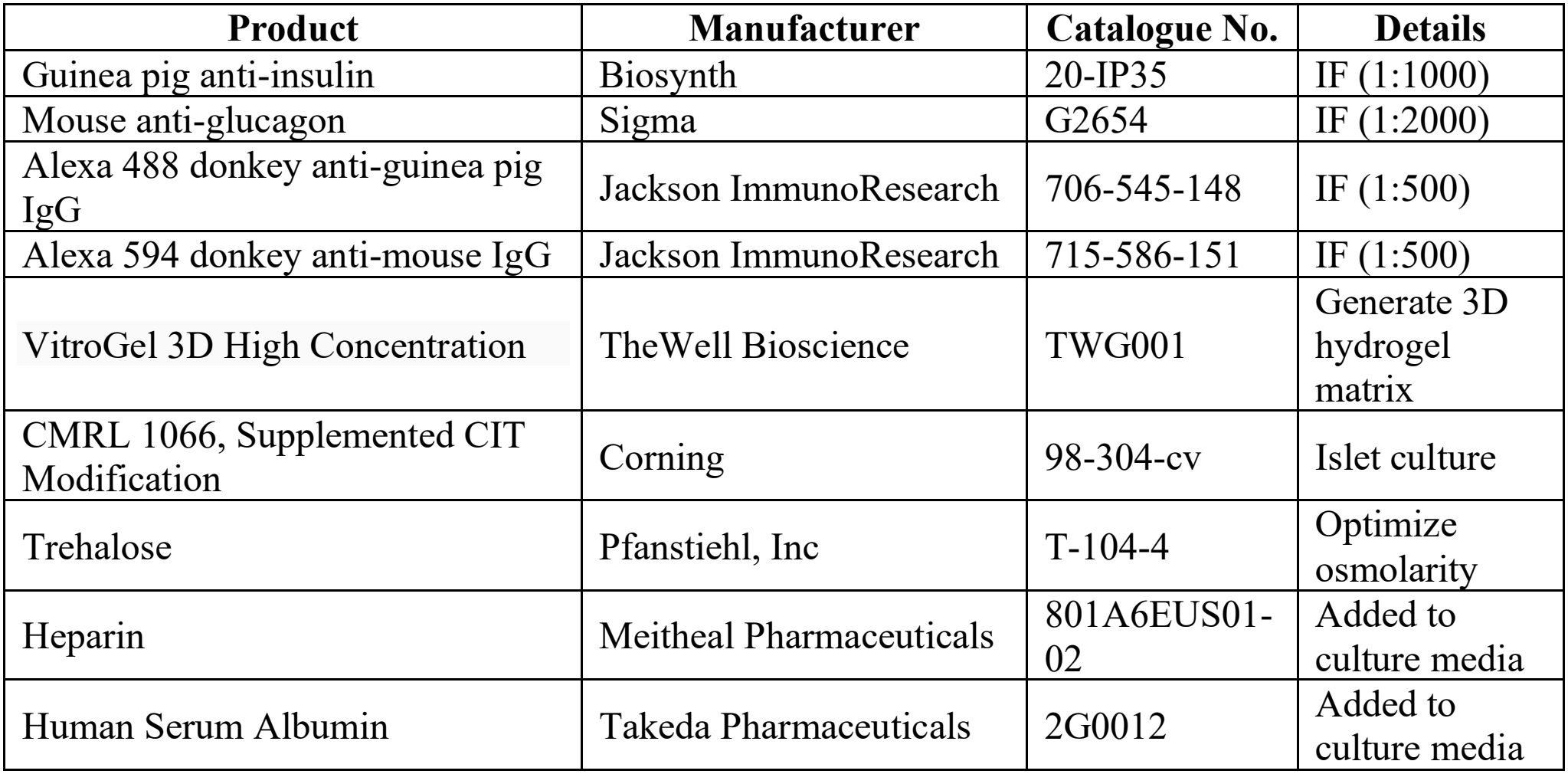
Reagents.

### mRNA preparation and bulk sequencing

Islets from 4 donors (#2-5, **Table 1**) were lysed in Trizol and stored at -80°C. Total RNA was extracted from cells using the Direct-zol RNA microPrep kit (Zymo Research) modified to maximize RNA yield. RNA was eluted in 10 mM TE Buffer, 0.1 mM EDTA and diluted with SEQguard Dino Preserve (Genovis). Purified RNA was submitted for bulk RNA sequencing (Plasmidsaurus, San Fransico, CA). The processed reads were quality filtered using fastp (v 0.24.0) with poly-X tail trimming, 3’ quality-based tail trimming, a minimum Phred quality score of 15, and a minimum length requirement of 25 bp. Quality of the filtered reads was assessed using FastQC (v 0.12.1). Filtered reads were aligned to the reference genome using STAR aligner (v 2.7.11b) with non-canonical splice junction removal and output of unmapped reads, followed by coordinate sorting using samtools (v 1.21). The unmapped reads were screened against a curated Mycoplasma reference panel using minimap2 (v 2.30) in short-read mode (-ax sr). Alignments were retained at mapping quality ≥20, sequence identity ≥90%, normalized alignment score ≥0.9, clipped-read fraction ≤0.5, and sequence entropy ≥1.5, then UMI-deduplicated using UMIcollapse (v 1.1.0) and summarized by species. Sample-level calls were generated using an internal classification procedure. An order level positive screen required at least 2 samples from the order, processed on the same sequencing library, to test positive. PCR duplicates were removed using UMI-based deduplication with UMIcollapse (v 1.1.0) using the directional clustering algorithm. Alignment quality metrics, strand specificity, and read distribution across genomic features were assessed using RustQC (v 0.2.1), with results aggregated into a comprehensive quality control report using MultiQC (v 1.33). Gene-level expression quantification was performed using featureCounts (subread package v 2.1.1) with strand-specific counting, exon and three prime UTR as the feature identifiers grouped by gene_id, a minimum read overlap fraction of 10%, a minimum mapping quality of 1, and fractional assignment of multi-mapping and multi-overlapping reads. Final gene counts were annotated with gene name, gene biotype, and other metadata extracted from the reference GTF file. Sample-sample correlations for the sample-sample heatmap were calculated using Pearson correlation on log2-transformed CPM-normalized counts of the 1,000 most variable genes, with samples ordered by hierarchical clustering. PCA was performed on z-score standardized log2(CPM) values of genes passing expression-level filtering.

### Differential gene expression

Gene expression analysis was done as described (Love et al., 2014). Final raw gene counts generated from the Plasmidsaurus alignment method were loaded into an RStudio environment and annotated with experimental metadata like treatment and time point pairings. Using DESeq2 (v 1.52.0), the samples were cleaned to only include genes ≥10 counts and present in ≥ 3 samples to reduce noise. A differential gene expression matrix was generated testing a statistical experimental design of pair + condition, in which Fresh and 3D samples from the same donor are paired to remove baseline variation, and then the condition of Fresh and 3D were tested. Generated log2 fold change (LFC) results were shrunk using lfcshrink apeglm method. Differentially expressed genes (DEGs) were defined as those with |log2FC| ≥2 and an FDR-adjusted P value <0.05. GSEA analysis was generated using fgsea (v 1.38.0) with msigdbr (v 26.1.0) Hallmark gene sets. Heatmaps were plotted using pheatmap (v 1.0.13) by applying a variance-stabilizing transformation to the data and then removing baseline effects using limma (v 3.68.4). The heatmaps were centered by row, when rows were clustered, and the complete Euclidean method was applied.

### IT in diabetic mice

Approval was provided by the Institutional Animal Care and Use Committee of City of Hope (IACUC protocol #22056). Severe combined immunodeficiency mice (NOD.Cg-Prkdcscid/J, Jackson Laboratories) received streptozotocin (Sigma-Aldrich) 50 mg/kg i.p. for 3 days. Animals with blood glucose >350 mg/dL for 2 days underwent transplantation of scaled-up long-term 3D hydrogel cultured (3D-2w) or fresh islets to the kidney subcapsular space. For all the surgical procedures, 2% inhalation rate of isoflurane was used for anaesthesia. Non-fasting blood glucose levels were then measured twice weekly. Diabetes reversal was defined as a blood glucose level of <200 mg/dL on two consecutive days. At week 4, an intraperitoneal glucose tolerance test (IPGTT) was performed after at ≥6 hours of fasting. Mice were administered glucose intraperitoneally at a dose of 2 g/kg body weight, and blood glucose levels were measured at 0, 15, 30, 60, and 120 minutes. Animals were humanely euthanized using 2% inhalation rate of isoflurane followed by cervical dislocation. The islet-bearing kidneys were obtained for tissue analysis as we published (Qi et al., 2026).

### Non-inferiority test

To evaluate whether scaled-up 3D-2w islets maintained *in vivo* efficacy equivalent to standard fresh islets, a non-inferiority test was conducted based on the mean percent improvement in blood glucose relative to pre-transplant baseline over 14 weeks post-transplantation. The non-inferiority (NI) margin was set at 21.9% and represented the retention of at least 50% of the active control (Fresh islet) effect size (defined by the U.S. Food & Drug Administration, 2016) and derived from historical clinical and preclinical islet transplantation efficacy data. An upper one-sided p <0.05 was considered statistically significant for non-inferiority.

### Immunofluorescent staining of human islets

Murine kidneys bearing human islets were fixed in 4% formalin, paraffin-embedded, and sectioned at 5 μm. Primary antibodies against human insulin and glucagon were applied overnight at 4°C, followed by fluorophore-conjugated secondary antibodies. Nuclei were counterstained with DAPI. Tile scans of confocal fluorescent images of islets were acquired on a Zeiss LSM 900 microscope with ZEN blue software (Carl Zeiss, White Plains, NY) and were analyzed using QuPath software. One islet graft-containing image per mouse was analyzed. The numbers of insulin-positive, glucagon-positive, and total cells within the graft region were determined using QuPath. The percentage of insulin- or glucagon-positive cells was calculated relative to the total number of cells within the region of interest. Each mouse was considered an experimental unit, and group-level results were calculated from 18 mice receiving fresh islets and 24 mice receiving 3D-2w islets, representing islet preparations from four organ donors.

### Statistical analysis and rigor

Cell assays were repeated ≥3 times with islet preparation from multiple donor organs. Murine studies used islets from the same organ transplanted in two or three mice. Researchers were blinded to islet donor details. Data in figures is presented as the mean ± SEM. Mean values were compared using a paired Student’s t test. All reported P values were two-tailed and considered significant if <0.05. Figures were generated with GraphPad Prism 10.4.2 (GraphPad Software, La Jolla, CA).

## 3 Results

### GLP scaled-up long-term 3D hydrogel cultured islets are on par with standard-of-care fresh human islets

3D hydrogel maintained small aliquots of human islets (∼300 IEQ/well) in 24-well plates for several weeks (Omori et al., 2024). To expand on this, large volume good manufacturing practice (GMP) chambers were used for 3D hydrogel culture of a clinically valid islet mass. The G-Rex 100 chambers accommodated 25,000-30,000 IEQ. Ten chambers yielded a clinically applicable islet mass (300,000 IEQ). As a control, islets were cultured in medium alone for 72 hours (Fresh) (**Figure 1**). Several modifications were implemented in the scale-up protocol to improve the islet recovery rate. First, a hydrogel-to-media ratio of 4:1 was used to lower stiffness during the gelation process. Second, to optimize osmolarity, the dilution and recovery solutions included Trehalose. The recovery rate from G-Rex 100 chambers was ∼76%. That volume scale-up would be feasible was indicated by the finding that the large volume long-term 3D hydrogel cultured islets showed morphology (**Figure 2A**), viability (**Figure 2B, D**), and purity (**Figure 2C**) equal to or better than 72-hour cultured islets. The GLP scaled-up long-term 3D hydrogel cultured islets were similar in average islet size and islet index compared to fresh islets (**Figure 2E, F**). Thus, the scale-up process did not increase islet cell death or adversely alter morphology. There was a tendency for the recovered scaled-up long-term cultured islets to be larger compared to fresh islets (157 μm versus 146 μm), although this did not reach significance. We reported a similar trend in recovered islets maintained in 3D hydrogel in 24-well plates (Omori et al., 2024). The reasons for this remain unknown.

**Figure 2.**
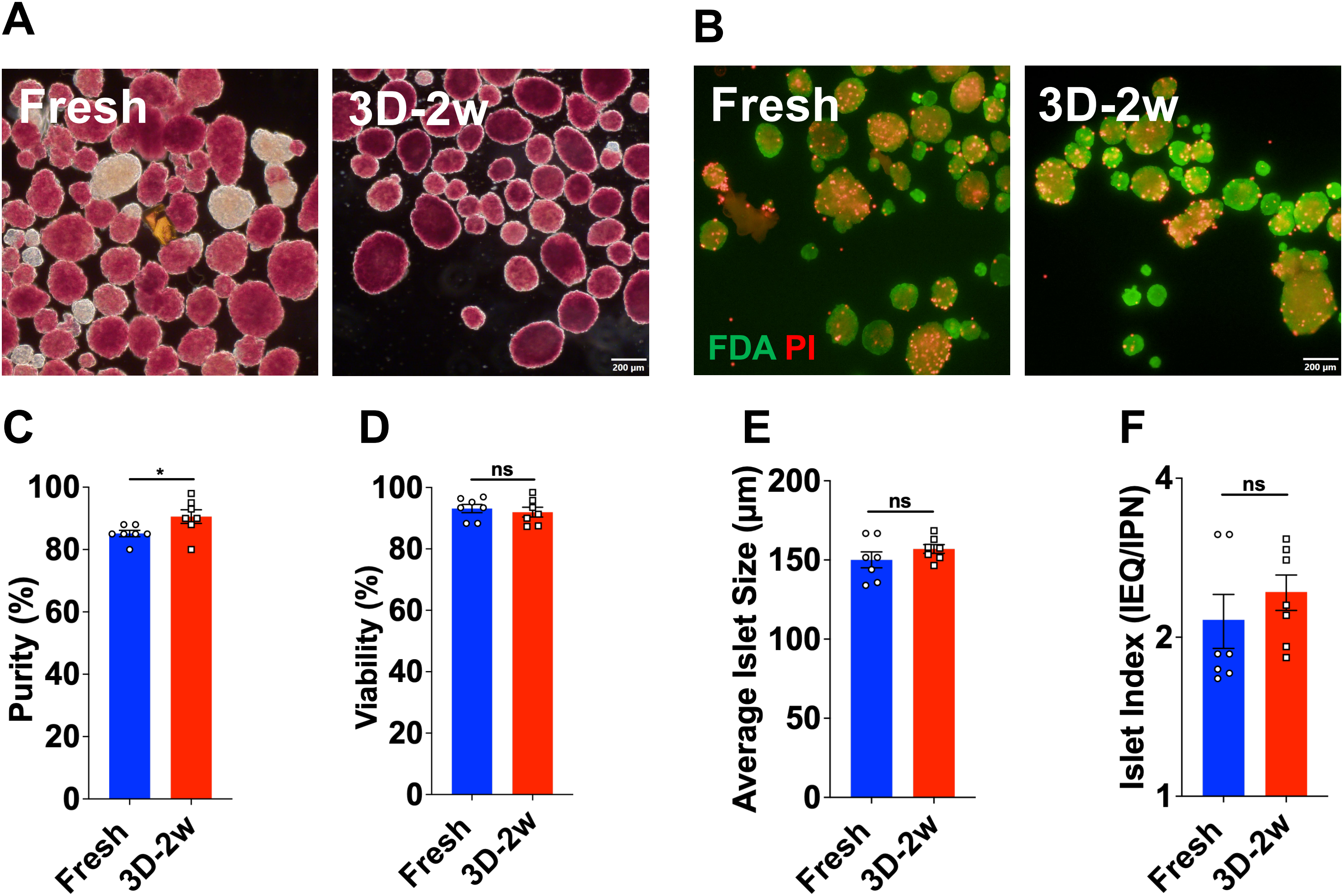
GLP scaled-up long-term 3D hydrogel cultured islets are on par with standard-of-care fresh human islets. GLP scaled-up long-term 3D islets were cultured for 2 weeks and fresh islets for 72 hours. Both were characterized for (**A**) morphology (dithizone-uptake), (**B**) fluorescein diacetate (FDA, live cells)/propidium iodide (PI, dead cells) staining for viability, (**C**) purity, (**D**) quantified viability, (**E**) average islet size, and (**F**) islet index. Data are presented as the mean ± SEM and are from seven experiments using islets from pancreata from five donors. Statistical significance was tested using a paired t test. **p<0.01; ns, not significant. Scale bar, 200 μm.

### GLP scaled-up long-term 3D hydrogel cultured islets function like fresh islets

Glucose-stimulated insulin release and stimulation index (SI) (Qi et al., 2026) are measures of beta cell glucose sensitivity and are the major QC release data that qualify human islets for clinical transplantation. At baseline, GLP scaled-up long-term 3D hydrogel cultured islets released more insulin, a pattern that persisted even after exposure to high glucose (**Figure 3A**) resulting in the SI trending non-significantly lower versus fresh islets (**Figure 3B**). Mitochondrial function may be assessed by the OCR (Sweet et al., 2008). At our center, the OCR assay is employed in islet phenotyping (Omori et al., 2024; Qi et al., 2026), but is not a clinical release criterion. In the presence of high glucose, the large volume long-term 3D hydrogel cultured islets had a reduced glucose-stimulated OCR fold change versus fresh islets (**Figure 3C**). The islet insulin content of GLP scaled-up long-term 3D hydrogel cultured islets and fresh islets were comparable (**Figure 3D**). Thus, on QC release tests, scaled up islets were better or comparable to fresh islets.

**Figure 3.**
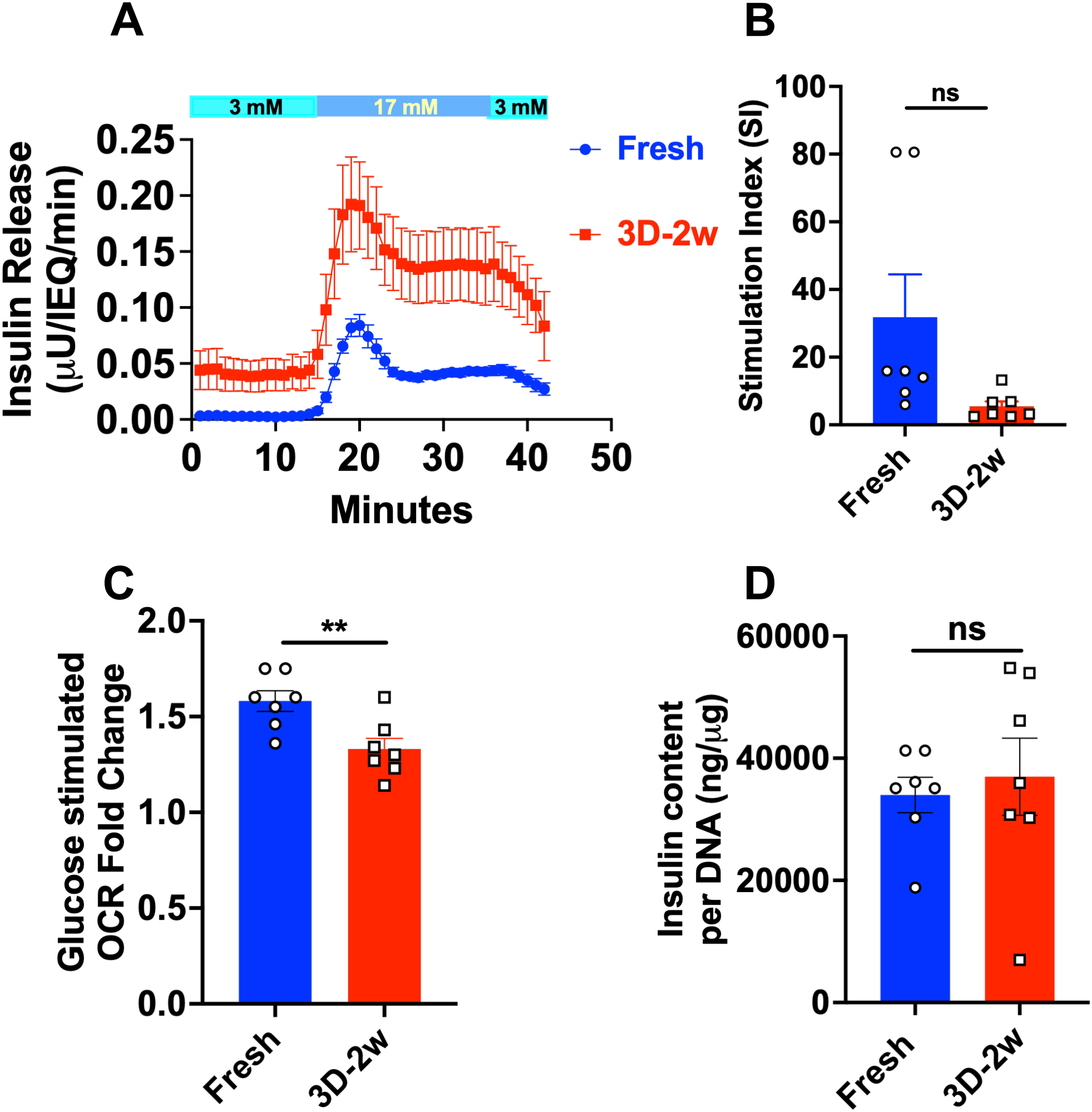
GLP scaled-up long-term 3D hydrogel cultured islets function like fresh islets. Long-term 3D hydrogel cultured islets (3D-2w, red) and Fresh islets (Fresh, blue) underwent perifusion glucose-stimulated insulin release testing and Seahorse oxygen consumption rate (OCR) analysis. Results from both groups were compared for (**A**) dynamic insulin release, (**B**) calculated stimulation index (SI), (**C**) glucose-stimulated OCR fold change, and (**D**) islet insulin content. Data are presented as the mean ± SEM from 7 experiments using islet preparations from 5 donors. Statistical significance was tested using a paired t test. **p<0.01. ns, not significant.

### 3D hydrogel markedly recasts the transcriptome of human islets

To take a deeper look into the impact of the technology, bulk mRNA sequencing of islets was carried out. Hierarchical clustering of all expressed genes showed transcriptional separation between 3D-2w and Fresh states while retaining pair-specific expression profiles. Heat maps (**Figure 4A**) emphasized substantial movement of the genome of the long-term 3D hydrogel cultured islets. These patterns were consistent between islet preparations from donors with varied demographics, biometrics, and life histories. Global RNA profiling across biological replicate pairs revealed high baseline transcriptional preservation. 13,825 genes (93%) were co-detected in 3D-2w and Fresh islets. Condition-specific gene pools were identified with 542 genes (4%) unique to the 3D-2w and 519 genes (3%) unique to fresh islets (**Figure 4B**). GSEA pathway analysis revealed enrichment of pancreatic beta-cell hallmark genes in the 3D-2w cultured islets, indicating preservation of beta cell identity (**Figure 4C**). Noteworthy was that 3D hydrogel conditions resulted in downregulation of pro-inflammatory, stress, and proliferation networks including TNFA_Signaling_Via NFKB, Allograft Rejection, EMT, and Angiogenesis (**Supplementary Material Figure S2**). Comparative transcriptomic analysis of the top 30 differentially expressed genes highlighted distinct patterns. 3D-2w islets demonstrated significantly upregulated functional islet maturation markers and transporters including *SLC2A2, HPCA, MAFA*, and *IAPP* (**Figure 5A, top**). Conversely, fresh islets exhibited more expression of stress-, matrix-, and progenitor-associated genes (*PSAT1*, *S100A2, ESAM, PODXL, ADAMTS4, ITGB3, MMP7, STC1, CAV1, MYC*) (**Figure 5A, bottom**). 3D hydrogel exposure also increased the expression of endocrine cell identity markers (*PDX1, MAFB, GCG, SST, IAPP*), once again suggesting enhanced maintenance of endocrine identity (**Figure 5B**).

**Figure 4.**
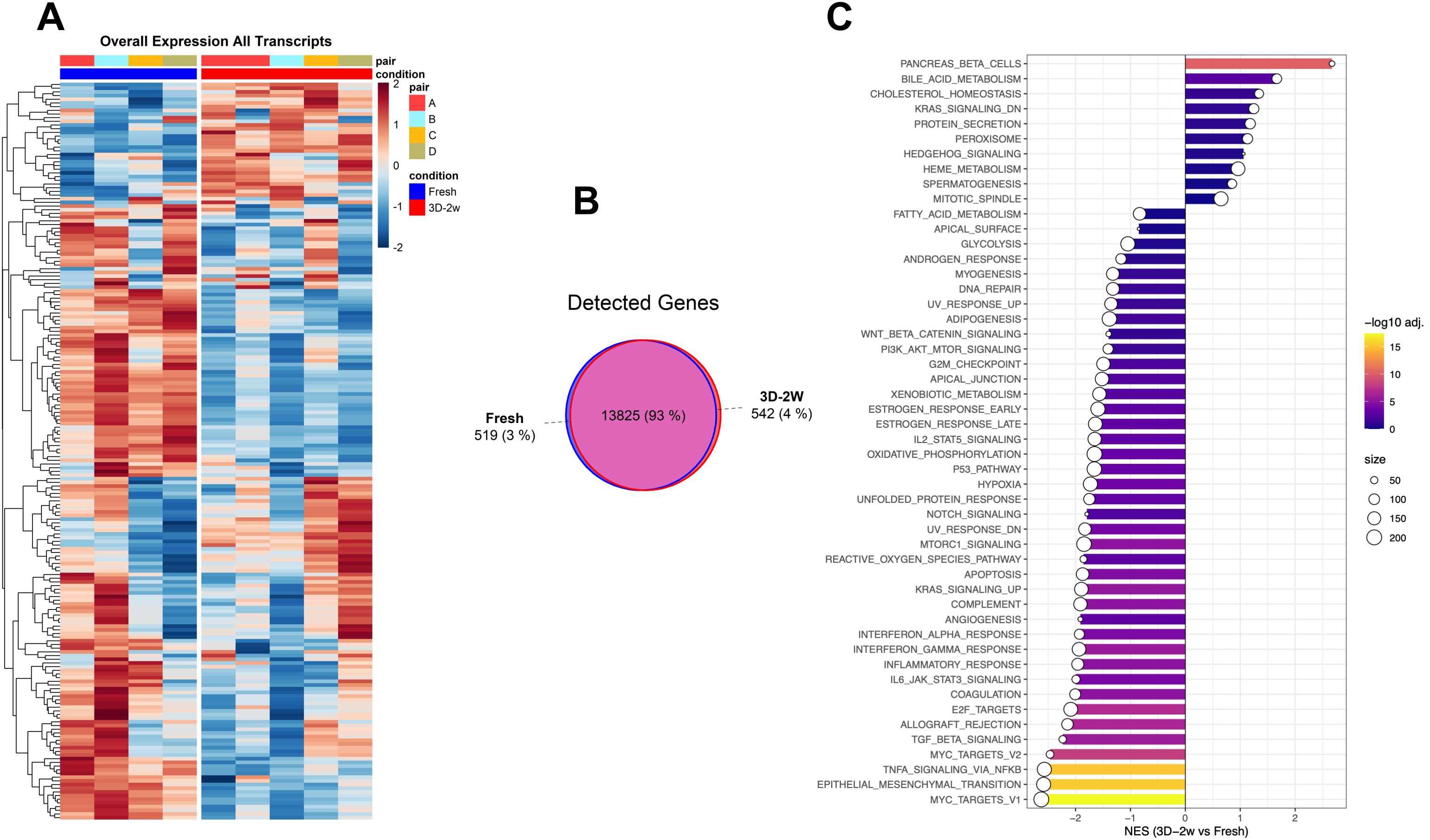
Overall transcript expression, gene detection overlap, and pathway enrichment analysis across 3D-2w and Fresh culture conditions. Hierarchical clustering heatmap displaying relative expression levels of all detected transcripts across paired samples (pairs A, B, C, D) under 3D-2w and Fresh culture conditions. (A) The color bar indicates Z-score normalized relative expression values ranging from blue (-2, lower expression) to red (2, higher expression). (B) Venn diagram showing the overlap of detected genes between Fresh and 3D-2w conditions. A total of 13,825 genes (93%) were co-detected with 542 genes (4%) unique to 3D-2w islets and 519 genes (3%) unique to Fresh samples. (C) Enrichment analysis of MSigDB v2026.1 hallmark gene sets (including Pancreas Beta Cells, MYC Targets V1, Epithelial-Mesenchymal Transition, TNFA Signaling via NFKB, Allograft Rejection) evaluated across conditions. Dot size represents gene set size (50 to 200 genes), and color scale indicates statistical significance (-\log_10 \adjusted p value ranging from 0 to 15).

**Figure 5.**
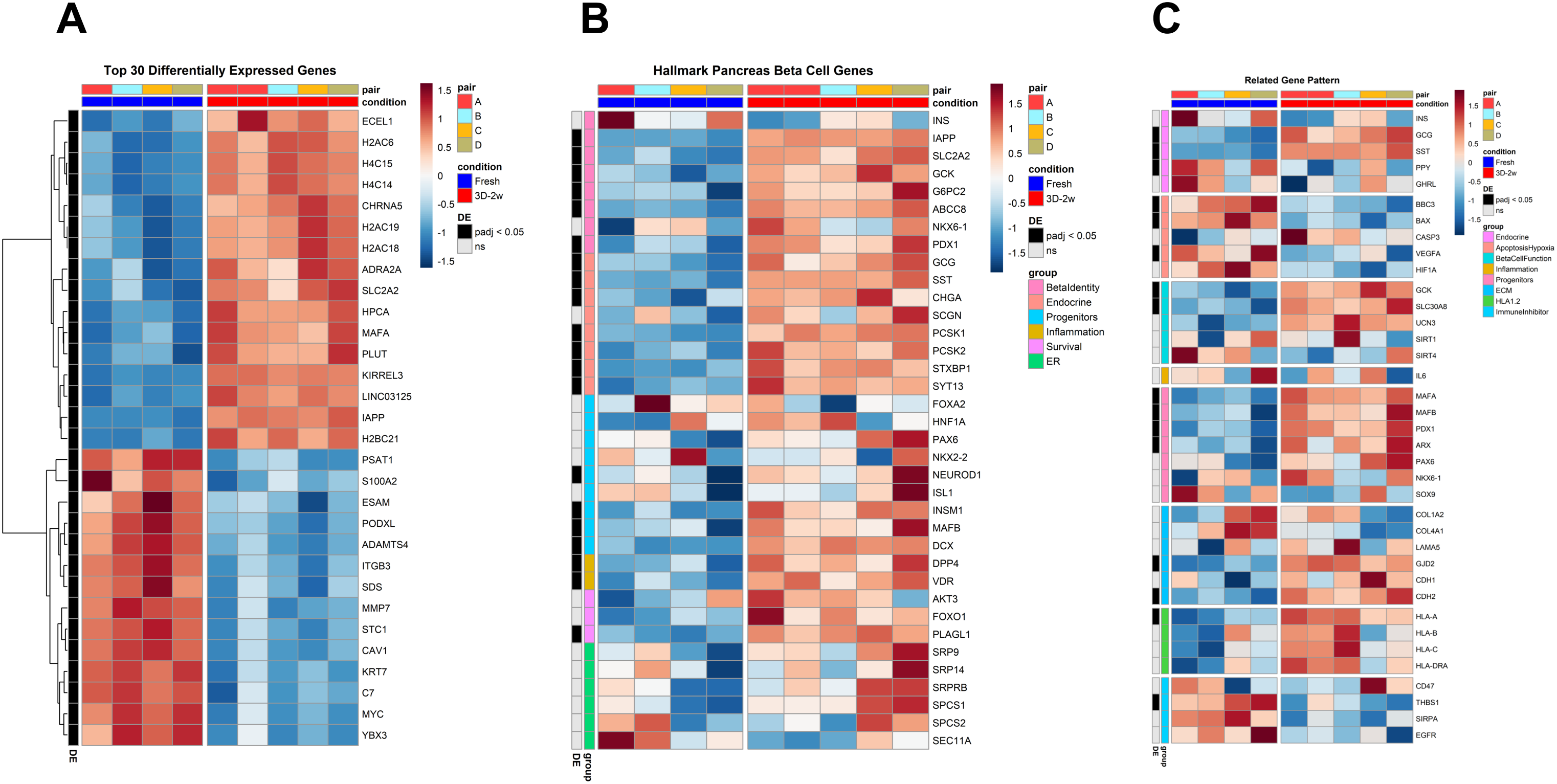
Top 30 differentially expressed genes, hallmark pancreas beta cell markers, and functional gene patterns in 3D-2w and Fresh conditions. (A) Heat map of the top 30 differentially expressed (DE) genes ranked by statistical significance across four biological sample pairs (pairs A– D) under Fresh (blue bar) and 3D-2w (red bar) conditions. (B) Expression profiles of hallmark pancreatic beta-cell and islet-related genes across Fresh and 3D-2w conditions. Left sidebar annotations highlight functional gene categories, including beta-cell identity (pink; *INS*, *IAPP*, *SLC2A2*, *GCK*, *PDX1*, *NKX6-1*), endocrine function (peach; *GCG*, *SST*, *PCSK1*, *PCSK2*), development and cell identity (cyan; *FOXA2*, *HNF1A*, *PAX6*, *NEUROD1*, *MAFB*), inflammation-related genes (gold; *DPP4*, *VDR*), cell survival and fate regulation (purple; *AKT3*, *FOXO1*, *PLAGL1*), and endoplasmic reticulum (ER)-related genes (green; *SRP9*, *SRP14*, *SPCS1*, *SPCS2*, *SEC11A*). (C) Heat map displaying expression patterns of selected genes grouped by biological function across conditions. Annotations delineate endocrine function (*INS*, *GCG*, *SST*, *PPY*, *GHRL*), apoptosis and hypoxia (*BBC3*, *BAX*, *CASP3*, *VEGFA*, *HIF1A*), beta-cell function (*GCK*, *SLC30A8*, *UCN3*, *SIRT1*, *SIRT4*), inflammation (*IL6*), development and cell identity (*MAFA*, *MAFB*, *PDX1*, *ARX*, *PAX6*, *NKX6-1*, *SOX9*), extracellular matrix (ECM), cell adhesion, and intercellular communication (*COL1A2*, *COL4A1*, *LAMA5*, *GJD2*, *CDH1*, *CDH2*), human leukocyte antigen (HLA) class I and II (*HLA-A*, *HLA-B*, *HLA-C*, *HLA-DRA*), and immunomodulatory genes (*CD47*, *THBS1*, *SIRPA*, *EGFR*). The color scale represents z-score-normalized expression levels ranging from blue (−1.5, lower relative expression) to red (1.5, higher relative expression). Additional annotations denote sample pair identity (pairs A–D), condition, and differential expression significance (DE; black square, adjusted *p*-value < 0.05; gray square, nonsignificant).

Pathways associated with apoptosis and inflammation were downregulated in the 3D hydrogel-cultured islets. Additionally, genes important for islet function such as ISL LIM homeobox 1 (*ISL1*) which regulates beta-cell maturation, NK6 homeobox 1 (*NKX6-1*) which maintains beta-cell identity and function, islet amyloid polypeptide (*IAPP*) which acts alongside insulin to regulate glucose homeostasis, and solute carrier family 2 member 2 (*SLC2A2*) which encodes the glucose transporter GLUT2, showed increased expression in 3D hydrogel-cultured human islets. Conversely, expression of pro-apoptotic thrombospondin-1 (*THBS1*) (Isenberg et al., 2005; Kaur et al., 2010), along with pro-inflammatory interleukin 6 (*IL6),* was decreased. However, expression of major histocompatibility class I genes *HLA-A* was significantly increased in the long-term cultured islets (**Figure 5C**). The potential implications of increased HLA-A gene expression in 3D hydrogel-cultured islets for clinical IT warrant further consideration.

### GLP scaled-up long-term 3D hydrogel cultured islets effectively restore glucose balance in diabetic mice

Transplantation of isolated human islets into diabetic immune-deficient mice subjects the islets to hypoxia (Stokes et al., 2013; Komatsu et al., 2018), ischemia (Wassmer et al., 2021), sterile inflammation (Kanak et al., 2014), and glucotoxicity. This bioassay is part of the islet quality control assessment at our center (Qi et al., 2026). Diabetic immune-deficient mice that received large volume long-term 3D hydrogel cultured islets normalized glucose at the same rate as diabetic animals given fresh islets (**Figure 6A, B**). Likewise, mice transplanted with the GLP scaled-up long-term 3D hydrogel cultured islets performed similarly on oral glucose tolerance testing as mice given fresh islets (**Figure 6C, D**). Finally, the diabetes reversal rate (**Figure 6E**) and overall survival after IT were similar between treatment groups (**Figure 6F**). Charting animal survival after islet transplantation is forward looking as data point to increased longevity after clinical IT (Isenberg and Kandeel, 2025).

**Figure 6.**
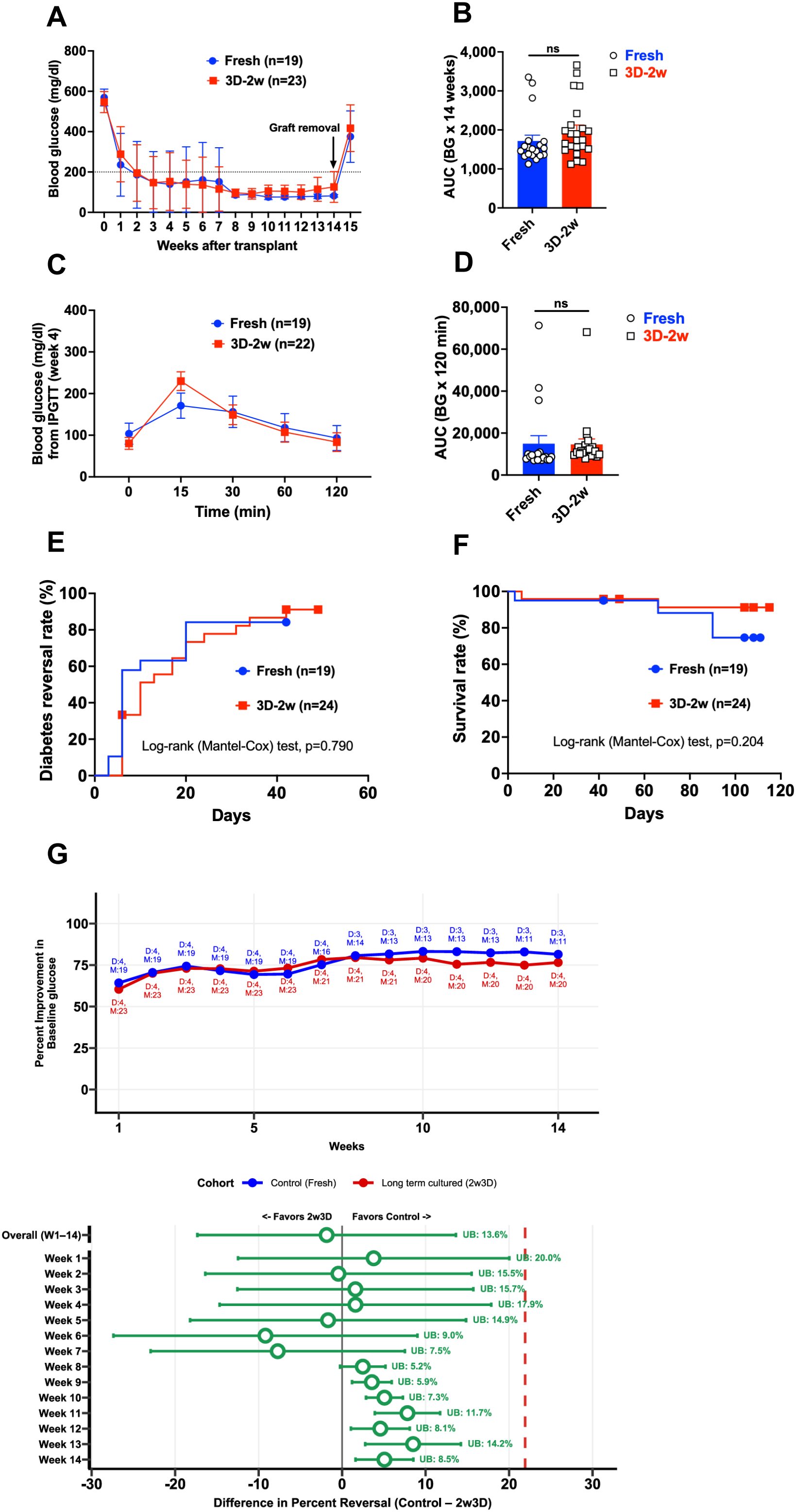
GLP scaled-up long-term 3D hydrogel cultured islets effectively restore glucose balance in diabetic mice. Long-term 3D cultured islets (3D-2w, red) and Fresh islets (Fresh, blue) and were transplanted under the kidney capsule of STZ-induced diabetic NOD SCID mice followed by blood glucose measurement and intraperitoneal glucose tolerance test (IPGTT). The results were compared in terms of (**A**) weekly averaged blood glucose levels, (**B**) area under the curve (AUC) of averaged blood glucose for 14 weeks, (**C**) blood glucose levels from IPGTT at week 4 post-transplantation, (**D**) AUC of blood glucose levels after 120 minutes from IPGTT, (**E**) diabetes reversal rate, and (**F**) survival rate. (**G**) Mean percent improvement in blood glucose relative to baseline in 14-week-old mice following transplantation of long-term (3D-2w, red) and fresh (Fresh, blue) human islets into the kidney subcapsular space. D, # of donors; M, # of mice. Non-inferiority forest plot point estimates and 95% CIs are based on the mean differences in blood glucose per week between long-term and fresh islets. (**H**) NI margin of 21.9% based on the preservation of at least 50% of the active control. Reversal of diabetes was defined as a blood glucose level <200 mg/dL on two consecutive days. Failure to reverse diabetes was when blood glucose levels never fell below 200 mg/dL or initially fell below 200 mg/dL but then rose above the threshold. The diabetes reversal rate was calculated by dividing the number of mice achieving reversal of diabetes by the total number of animals that underwent islet transplantation. The survival rate was calculated as the number of live animals over the number of animals transplanted. Data are presented as the mean ± SEM as applicable. Kaplan-Meier analysis was used to generate graphs of diabetes reversal and survival rates. Statistical analysis was done by Log-rank (Mantel-Cox) test and P<0.05 was considered significant; ns, not significant.

### Scaled-up long-term 3D hydrogel cultured islets are not inferior to fresh islets in clinical success-associated metrics

Over a panel of readouts, GLP scaled-up 3D hydrogel cultured islets were found to be on par with fresh islets. Still, it was unknown if they showed *in vivo* equivalency. Thus, the mean percent improvement in blood glucose relative to baseline at 14 weeks following transplantation was determined (**Figure 6G**). Based on a preservation of at least 50% of the diabetes reversal effect of fresh islets, the non-inferiority margin was set at 21.9%. The outcome of the non-inferiority test was “Pass” showing that the diabetes reversal rate of the large-volume long-term 3D hydrogel cultured islets was not inferior to that of fresh islets (**Figure 6H**).

### GLP scaled-up long-term 3D hydrogel cultured islets strongly express insulin and glucagon

Immunofluorescence staining of tissue sections of kidneys containing long-term cultured islets showed islet expression of insulin and glucagon similar to that observed in transplanted fresh islets (**Figure 7A, B**) connoting that the 3D islets stably retained endocrine cells after the hyperglycemic and ischemic stress of transplantation. This is apropos since our goal is to render a stable cell product for clinical IT.

**Figure 7.**
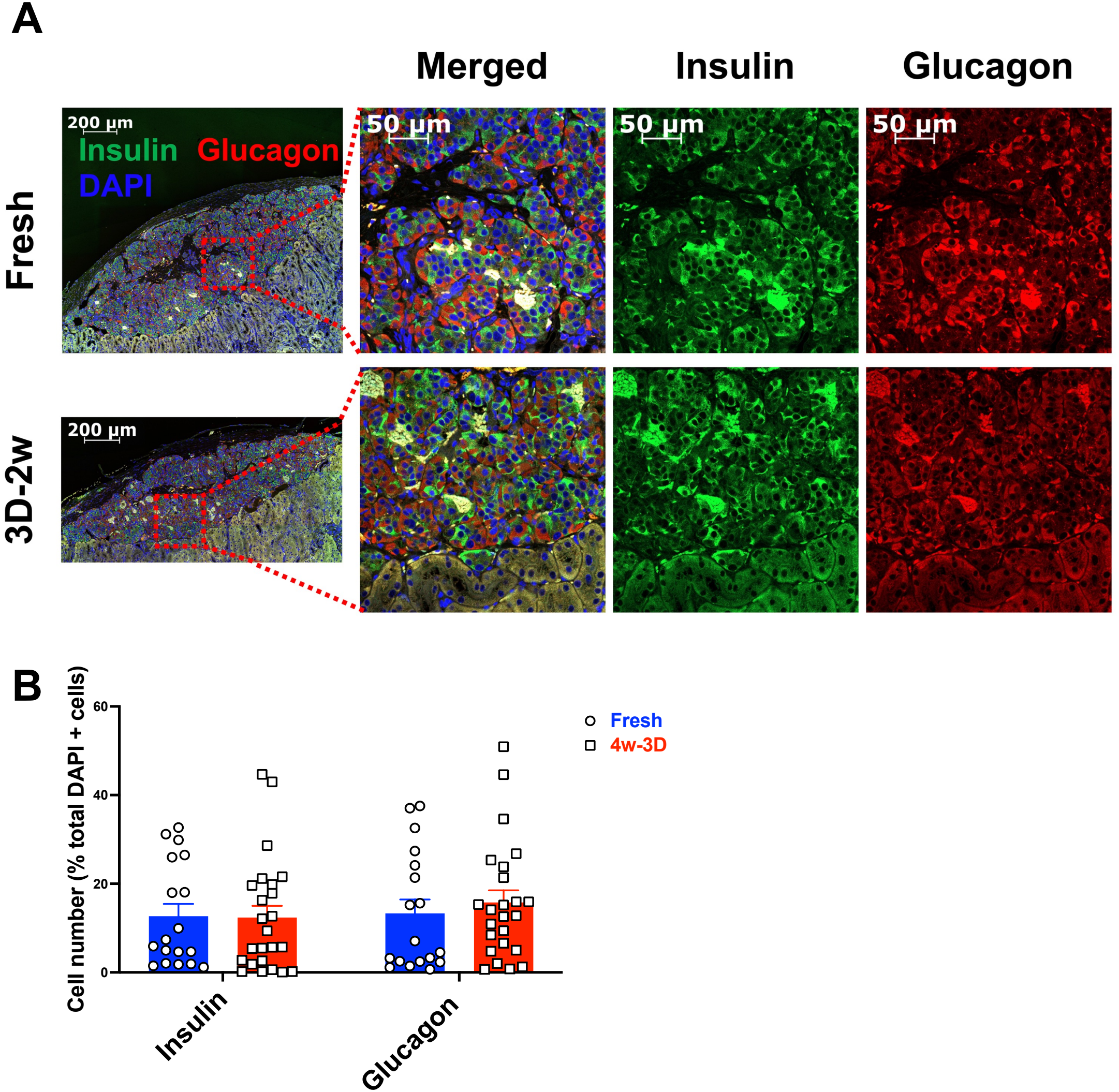
GLP-scale-up, long-term 3D hydrogel-cultured islets preserve insulin- and glucagon-positive cell populations following transplantation. GLP-scale-up 3D hydrogel-cultured islets (3D-2w) or fresh islets (1,200 IEQ per recipient) were transplanted under the kidney capsule of streptozotocin-induced diabetic NOD SCID mice. (A) Representative immunofluorescence images of insulin and glucagon staining in kidney sections containing transplanted islet grafts. Boxed regions showing enlarged views are on the right. (B) Quantification of the percentage of insulin- and glucagon-positive cells using QuPath image analysis software. One graft-containing image per mouse was analyzed, and the percentage of positively stained cells relative to the total number of cells within the graft was calculated. Each mouse contributed one data point, with 18 mice in the Fresh group and 24 mice in the 3D-2w group, representing islet preparations from four organ donors. Data are presented as mean ± SEM. Scale bars: 200 µm in overview images and 50 µm in enlarged images.

## 4 Discussion

This study demonstrates successful GLP scale-up of a biocompatible 3D hydrogel culture platform that supports and optimizes clinical-scale human islet mass (≥ 300,000 IEQ) for 2 weeks with stable viability, functional potency, and *in vivo* therapeutic efficacy. G-Rex chambers were used in the culture of primary and engineered immune cells (Bajgain et al., 2014; Xiao et al., 2018; Gagliardi et al., 2019; Gotti et al., 2022), but their use with human islets has not been reported. Employing cGMP-compliant G-Rex 100 chambers, we established a scalable manufacturing protocol to bridge the gap between the laboratory and IND-enabling experiments. Each chamber contains a silicone membrane that permits diffusion of gas from the bottom of the container to augment gas exchange. Indeed, supplemental oxygen was useful in islets maintained for 2 weeks (Komatsu et al., 2019). We found that the G-Rex chambers allowed for high recovery and viability of 2-week cultured islets, consistent with better delivery of air to the interior of the flask. Despite initial concerns over the shape and size of the chambers, hydrogel islet seeding and gelation were straightforward. A ratio of 30,000 IEQ islets to 18 ml hydrogel per chamber was most satisfactory. Optimizing the hydrogel formulation to a 4:1 mixing ratio lowered matrix stiffness, while adding Trehalose addressed possible osmotic injury. The price of the materials was approximately $1,000 per scale up run and very little compared to the cost of clinical IT (Beckwith et al., 2012; Schive et al., 2017).

Adaptations applied to the scale-up of other cell products included closed systems, successive transfers to larger culture platforms, and optimization of shear stress and cell aggregation (Simaria et al., 2014; Lee et al., 2022). These maneuvers, helpful for growing cells in suspension, were deemed unsuitable for human islets. For example, aggregation of engineered insulin-producing cells (Dayem et al., 2019) had a negative impact on cell morphology (Hilderink et al., 2015). As organoids, islets contain multiple cell types in varying ratios. The process of isolation from the surrounding pancreata seeks to retain these relationships and not disrupt the islet-intrinsic extracellular matrix. Beyond islets, the extracellular matrix occupies an advantageous role in engineered organoids (Ge et al., 2024). The present results emphasize the value of gentle separation of islets from the pancreas and the protective biomechanical support obtained from the 3D hydrogel matrix.

Scalable technology is applicable to clinical and research settings. It provides large numbers of islets from a single donor for multiple assays over an extended time permitting modifications of treatments and built-in historical controls. Given the heterogeneity of donated pancreata (Qi et al., 2026), this could improve the reproducibility of data. Additionally, our protocol is cGMP-compatible, although the composition of the 3D hydrogel may need to be shared. For individuals with severe T1D, scalable technology would be appropriate for situations where logistics make IT challenging such as combined kidney islet transplantation (Vantyghem et al., 2019; Rickels et al., 2022). However, in the U.S., the licensure of IT (Piemonti et al., 2021) may influence the incorporation of the scalable technology.

Culturing islets in extracellular matrix altered RNA levels (Omori et al., 2024; Pliner et al., 2024), but an overarching view of changes in the islet transcriptome was pending. Scaled-up 3D hydrogel cultured islets underwent consistent gene changes with less expression of harmful pro-death and pro-inflammatory genes despite the heterogeneity of the organ donors. For example, human islets exposed to the biomechanical signaling of 3D hydrogel had downregulation of TSP1. This might be beneficial as we noted that human islets from non-diabetic donors make substantial TSP1 (Erdem et al., 2023), that TSP1 is a pro-death signaling protein (Isenberg et al., 2008a), that it drives ischemia-reperfusion injury (Isenberg et al., 2008b), and that it increases transplant failure (Isenberg et al., 2008c). Also germane, we reported that hypoxia increased TSP1 in human cells (Labrousse-Arias et al., 2016), which was not resolved by return to normoxia (Rogers et al., 2016). Considering these points, less TSP1 RNA in the 3D hydrogel cultured islets could, in part, account for their pre-clinical *in vivo* success.

The GLP-scalable 3D hydrogel culture technology is applicable to stem cell-derived islets (SC-islets) (Hogrebe et al., 2023; Wang et al., 2024; Takahashi et al., 2026). Culturing SC-islets within a low-stiffness, cGMP-compliant 3D hydrogel matrix will enforce physical separation of cells while supplying biomimetic ECM cues that suppress anoikic and pro-inflammatory signaling. Further, the long-term culture technology would be useful in situations where individuals undergo pancreatectomy and immediate re-infusion of self-islets. It would increase islet purity and allow for complete metric analysis prior to re-infusion.

This study suggests opportunities for refinement. First, the technology might be modified to incorporate a closed G-Rex chamber system. The process now requires media changes be completed by hand. Adapting this to a closed system capable of aspiration and filling of the chamber at appointed times will improve uniformity. Such a refinement is reasonable if the technology is used often. But annual and aggregate IT numbers (Berney et al., 2022) do not yet justify this. Further, the divergence in OCR between scaled-up and fresh islets and the overexpression of MHC gene RNA should be pursued as these could implicate the technology. Another point for caution is assuming that success of the GLP scaled-up islets on the benchtop and in mice will translate to success in individuals with severe T1D.

To summarize, a cGMP protocol was advanced that allowed for the long-term 3D hydrogel culture of a high-quality islet mass sufficient for clinical IT. The resultant islet cell product was found to be not inferior to fresh islets in metrics correlated with insulin freedom after clinical IT.

## 6 Author Contributions

MQ, KO, and JSI conceived the manuscript. MQ, KO, CO, LV, JV, AT, SB, NG, JC, JM, JCQ, KJ, TKM, and KTA conducted experiments, gathered data, carried out analysis, and prepared figures. MQ, KO, CO, JSI, and FK provided scientific input, interpreted data, and designed figures. MQ, KO, and JSI wrote the manuscript. All authors approved the final manuscript.

## 8 Acknowledgments

The authors gratefully acknowledge the organ donors and their families. We thank Dr. John Huang (TheWell Bioscience, Monmouth Junction, NJ) for technical support.

## Supplementary Material

**Supplementary Figure S2.**
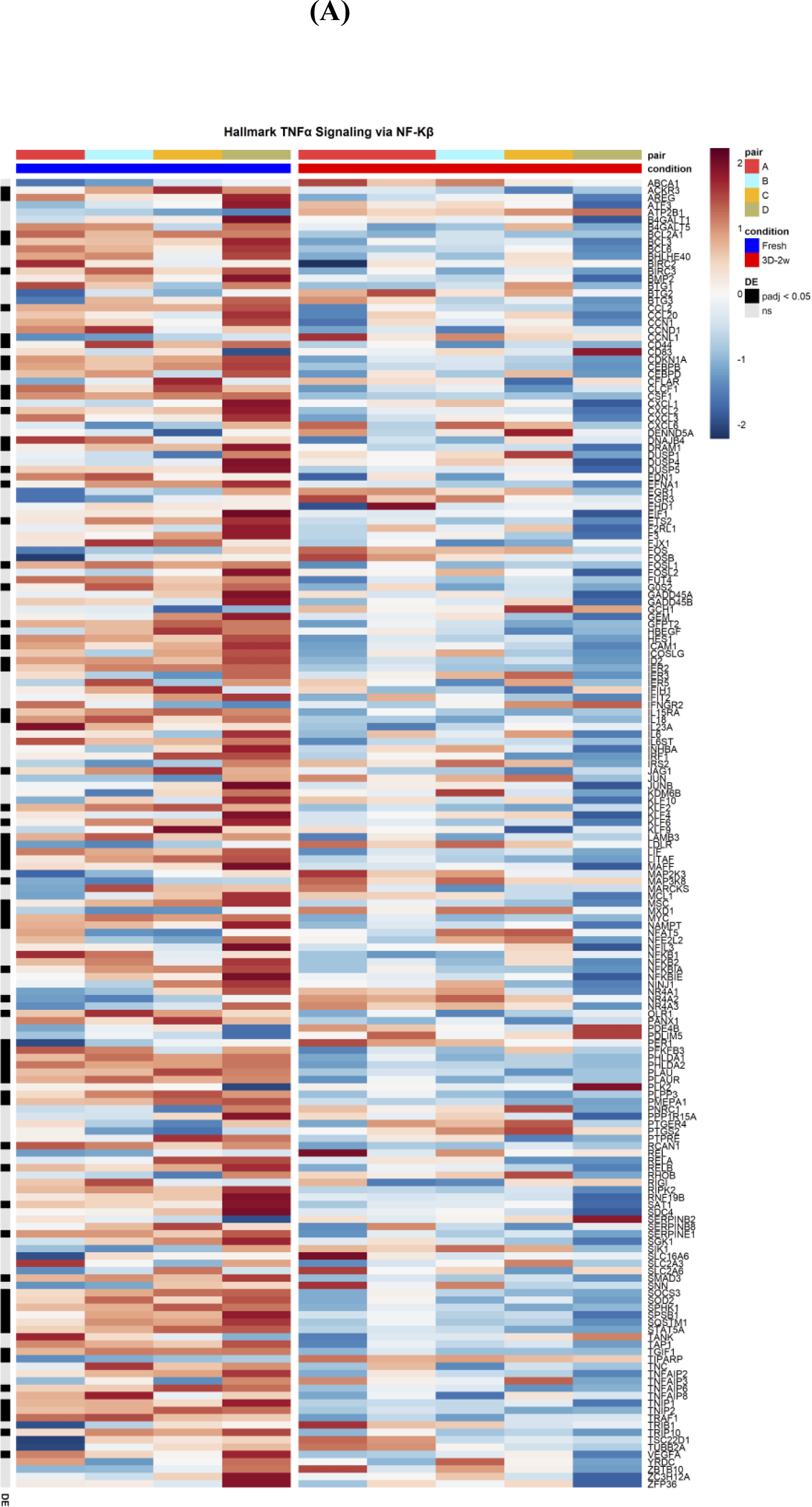
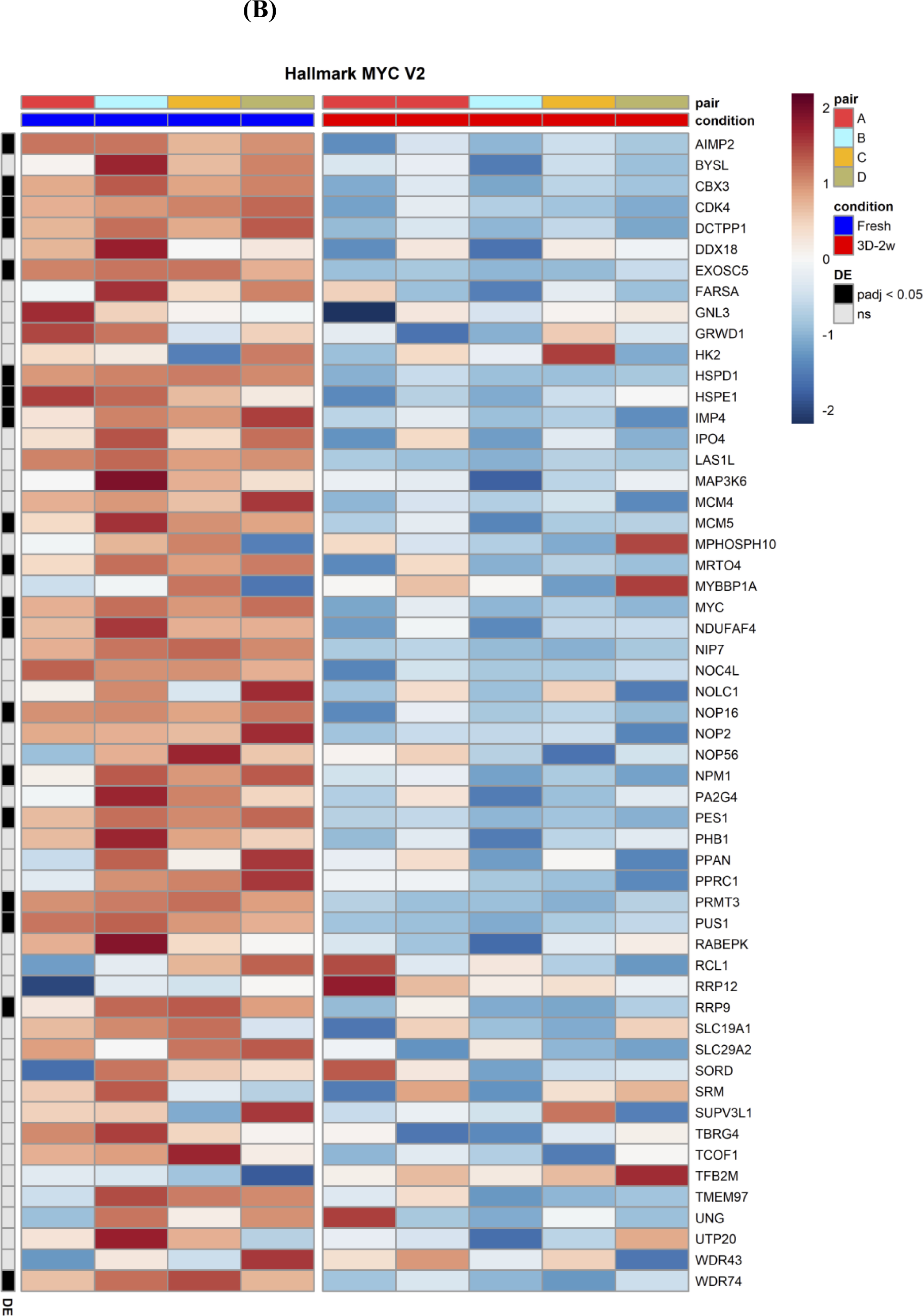
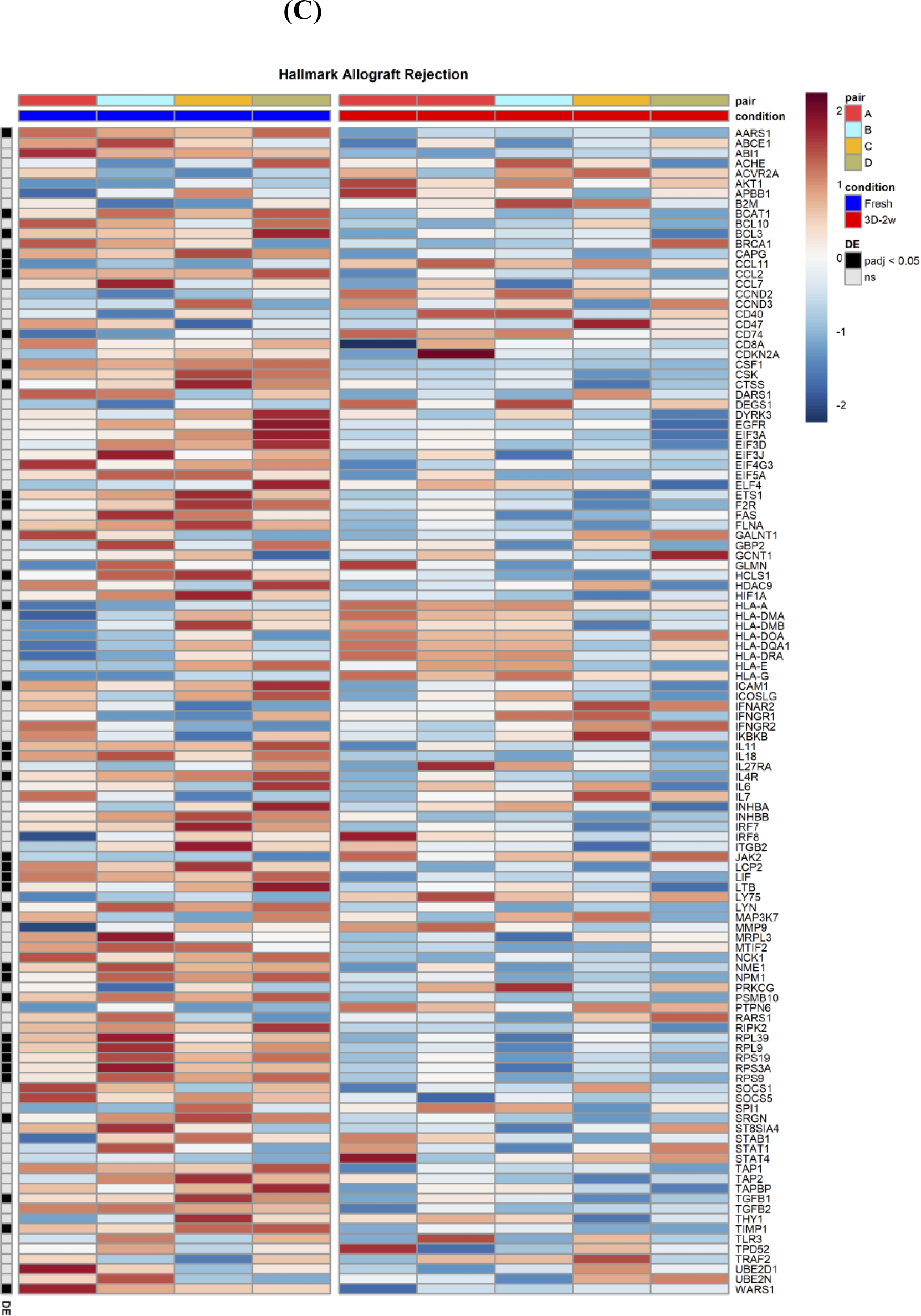
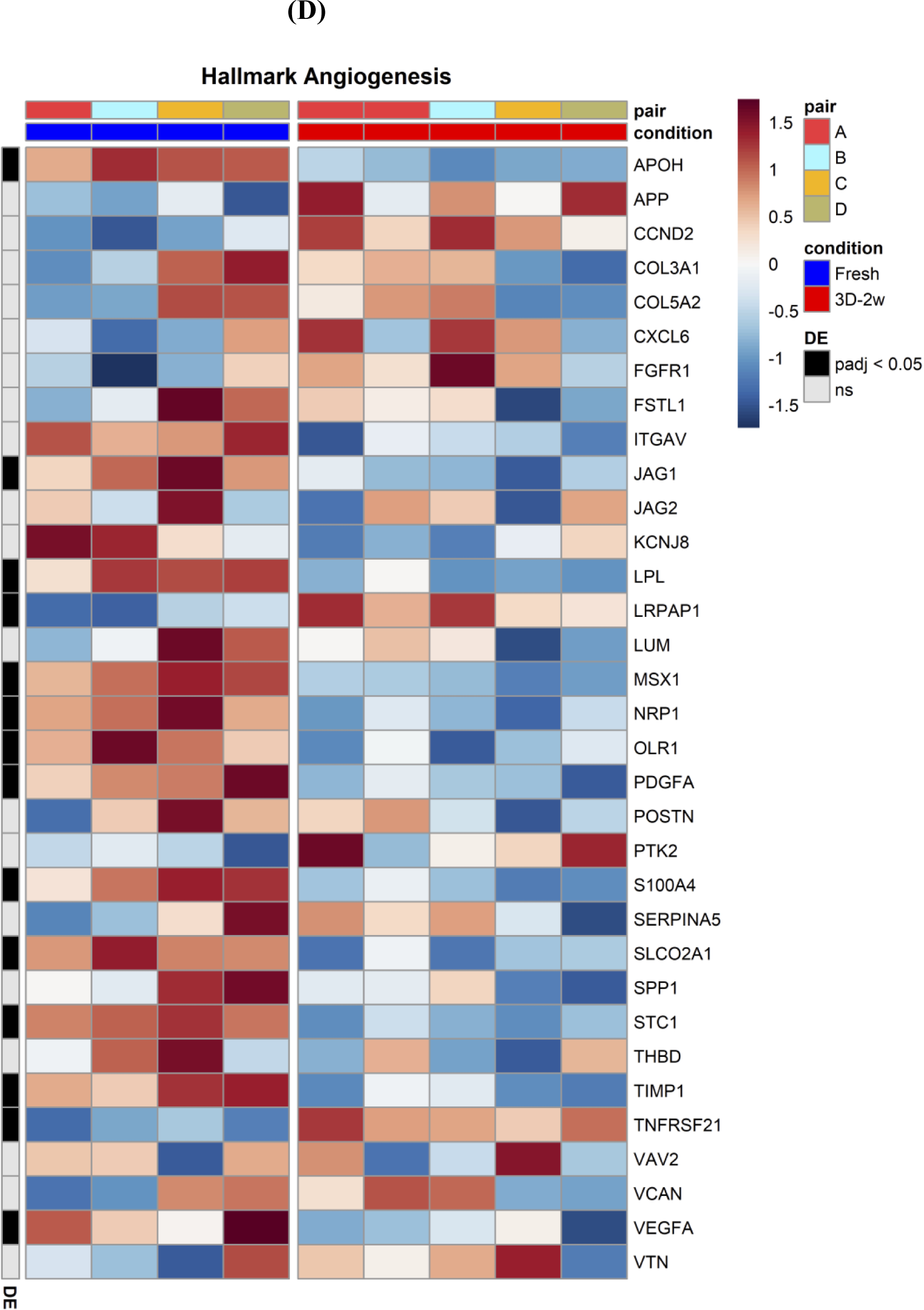
Relative gene expression heatmaps of hallmark pathways. Heatmaps display relative gene expression profiles across four hallmark pathways: TNFα Signaling via NF-κB **(A)**, MYC V2 **(B)**, Allograft Rejection **(C)**, and Angiogenesis **(D).** Relative gene expression levels for each gene (rows) across sample conditions (columns) are indicated by the z-score color gradient bar on the right, ranging from dark red (high expression/upregulated) to dark blue (low expression/downregulated). Individual sample columns are grouped and annotated along the top by experimental condition (Fresh, indicated in blue; 3D-2w, indicated in red) and biological sample pair (A, B, C, and D, color-coded by top bar markers). The vertical track on the far left (DE) highlights differential expression status, where solid black boxes denote statistically significant differential expression (padj < 0.05) and light gray boxes indicate non-significant changes (ns).

